# Transcriptomic Shifts in *Photobacterium mandapamensis* during symbiosis with a *Siphamia* host

**DOI:** 10.64898/2026.12.02.770875

**Authors:** Magdalena L. Warren, Alison L. Gould

## Abstract

Facultative symbionts must possess the functional flexibility to persist in both host-associated and free-living environments. This bipartite lifestyle requires them to accommodate markedly different environmental conditions. Cardinalfish in the genus *Siphamia* house their symbiotic bioluminescent bacterium, *Photobacterium mandapamensis*, within a specialized light organ attached to its gut. As a facultative symbiont, *P. mandapamensis* can live both freely in the seawater and associated with its host, raising the important question of how it modifies its gene expression to tolerate the two environments’ starkly contrasting conditions. Though most vertebrate-microbe symbioses are too complex to identify the symbiont transcriptional modifications required to persist in its host, this unique, naturally binary vertebrate symbiosis allows us to investigate the pathways vital to the persistence of *P. mandapamensis* in the *Siphamia* light organ. In this study, we performed transcriptomic analyses of *P. mandapamensis* in three conditions: within the light organ, in seawater, and in LSW media. We identified 2,619 differentially expressed genes, with genes involved in bioluminescence, microaerobic respiration, protein synthesis, and oxidative stress mitigation upregulated in the host’s light organ, and genes related to motility, virulence, nutrient scavenging, biofilm formation and septal wall synthesis downregulated in symbiosis. The results of this study pinpoint the functional shifts that support *P. mandapamensis* in the microaerobic environment of the *Siphamia* light organ. Together these findings further our understanding of the functional flexibility required to persist in the bipartite lifestyle of a facultative marine bacteria and gain new insight into the host conditions within the *Siphamia* light organ.

## Introduction

Vertebrate-microbial symbioses are ubiquitous in nature and span the spectrum of symbiosis from pathogenic to mutualistic (1, 2). Many organisms have developed specialized organs to house and control microbial symbionts that confer an advantage to the host (3). Examples of these include plants with root nodules that house nitrogen-fixing bacteria (4), the rumen of cows where populations of bacteria that help them digest food and serve as a source of nutrition are maintained (5), the human appendix which may serve as a reservoir of beneficial gut bacteria (6), and the light organ of the *Euprymna scolopes*-*Vibrio fischeri* system that helps the squid evade potential predators (7). Whereas the development of these types of symbioses is well understood in invertebrate and plant hosts, analogous relationships in vertebrates have proven challenging to study due to their complexity, i.e. the hundreds of symbiont species associated with the vertebrate host (2). In cases where the symbionts are acquired from the environment, such as in the vertebrate gut microbiome, it is difficult to tease apart how the many symbionts respond to host-induced versus environmental pressures. Investigation of these symbiotic responses in simpler models, such as that of the siphonfishes, *Siphamia spp.*, which maintain a highly specific and stable association with the luminous bacterium, *Photobacterium leiognathi* subspecies *mandapamensis*, hereafter referred to as *P. mandapamensis* (8) may help tease apart the intricacies of these interactions. The facultative nature of the symbiosis between *P. mandapamensis* and *Siphamia* hosts allows us to investigate the effects of host-derived and environmental pressures on the single symbiotic species.

Siphonfish house their bacterial symbiont in a specialized ventral light organ that is attached to the intestine (9). Unlike many mutualisms that rely on vertical transmission, light organ aposymbiotic *Siphamia* larvae, i.e. larvae with no bacterial symbionts residing in their light organ, establish this partnership through environmental acquisition of their symbiont from the surrounding seawater (10, 11). In this symbiosis, *P. mandapamensis* must retain the ability to survive in the environment as well as within the host light organ, in contrast to vertically acquired symbionts that have lost the ability to live independent of their host. Though this symbiosis is highly specialized on the Siphonfish side, *P. mandapamensis* persists freely in marine environments and associates more generally with the light organs of diverse fish species (12).

The binary *Siphamia*-*P. mandapamensis* association offers a tractable model to investigate the mechanisms of vertebrate-microbe symbioses. As nocturnal foragers, siphonfish reflect the light emitted by *P. mandapamensis* from their light organ across their ventral surface, likely camouflaging themselves from predators via counterillumination (8). The light organ is morphologically complex, actively regulates light emission, and undergoes differentiation upon colonization by the symbiont (9, 10). It contains hundreds of chambers of epithelial tissue where the symbiont is housed. It is connected ventrally to the intestine via a duct. Ingested *P. mandapamensis* cells pass from the intestine into the light organ while other bacteria passing through the intestine are denied entry into the light organ (9). Experimental rearing of light organ aposymbiotic larvae has demonstrated that the host initiates symbiosis in their light organ via environmental uptake only after a critical period of at least one week of post-hatch-release development (10), supporting a model in which host developmental cues and microbial traits co-regulate symbiosis initiation. However, the effects of contrasting environments, i.e. open ocean, within a light organ, or in a lab culture, on *P. mandapamensis* gene expression and metabolism have yet to be described.

Studying this naturally binary system may shed light on the flexibility of the facultative symbionts in more complex microbial ecosystems, such as the vertebrate gut microbiome (2). Outside the host, a facultative bacterium must scavenge for nutrients, adhere to abiotic surfaces, persist in highly variable abiotic conditions, and be primed to associate with a host at a moment’s notice (13, 14). Within the host, a facultative symbiont must contend with the host’s immune response and control (15). The bipartite lifestyle of *P. mandapamensis* provides a tractable system in which to identify the changes in gene expression and predict metabolic pathways required to persist in these two contrasting environments.

In this study, we report the first transcriptomic profiling of *P. mandapamensis* under three conditions: within the light organ, in nutrient-rich media, and in artificial seawater, to identify the shifts in gene expression associated with symbiosis. By contrasting the symbiont’s gene expression across these environments, we aimed to uncover the functional strategies the symbiont uses to transition between a free-living and symbiotic state in this vertebrate model.

## Methods

### Specimen collection and sample preparation

*Siphamia fuscolineata* specimens were collected at approximately 33 m depth near Verde Island, Philippines (13.571 N, 121.057 E) and shipped to the California Academy of Sciences (CAS) where they were maintained in tropical saltwater aquaria at the Steinhart Aquarium. After acclimation to aquarium conditions, five individuals were euthanized following an approved protocol by CAS’ Institutional Animal Care and Use Committee (IACUC 2021-12), their light organs were aseptically dissected, and the rest of the fish were immediately flash frozen and stored at −80°C. The five light organs were each homogenized in 500 mL of PBS buffer and used to inoculate liquid cultures described below. The remainder of the light organ homogenate was spun down into a cell pellet and stored at −80°C.

### Symbiont cultivation

Ten µl aliquots of a 2 x 10^5^ cells/ml dilution of the light organ homogenate from each of the five fish described above were used to inoculate 100 ml of sterile seawater (Instant Ocean) and LB Lennox Broth in 70% Instant Ocean (LSW) media. The liquid cultures were grown for 12 hours at 28°C in a shaking incubator, after which, the samples were spun down (3220 G for 10 min) in 50 ml conical tubes. The resulting cell pellets were resuspended in 1.5 ml of RNAlater and stored at −80°C.

### RNA extraction and library preparation

Total RNA was extracted from the bacterial and light organ cell pellets described above using New England Biolabs’s Monarch Total RNA Miniprep Kit following the manufacturer’s protocol. The samples were then sent out for cDNA library preparation and paired-end (150bp) bulk RNA and dual RNA sequencing of the cultured samples and light organ samples, respectively, was performed on an Illumina NovaSeq 6000 platform by Novogene (Sacramento, CA). All samples were prepared using rRNA removal to ensure that bacterial mRNA, which does not typically contain poly A tails, was retained.

### Photobacterium mandapamensis transcriptome assembly and annotation

Bulk and dual RNA sequencing reads were quality trimmed and adaptors were removed with fastp version 1.3.6 (16) with a minimum Phred score of 20, an unqualified percent limit of 40%, a maximum of five unknown bases per read, and a minimum length of 50 base pairs. The *S. fuscolineata* Sfusco_v1.1 genome (GCA_052576435) and *P. mandapamensis* Ik8.2 genome (GCF_030685395.1) were concatenated into a combined reference genome (17). We indexed the reference genome with samtools (version 1.21) and built a combined hisat2 index (version 2.2.1) (18–20). All the filtered RNA sequences were mapped to this combined index with hisat2 and sorted into host and symbiont sequences using samtools (Table S1). Sequences mapping to *P. mandapamensis* were kept for downstream analysis. An individual *P. mandapamensis* transcriptome was built for each sample using Stringtie in reference guided mode, and individual sample transcriptomes were merged into a single transcriptome with Stringtie (21). Coding regions in the transcriptome were predicted with TransDecoder (version 5.7.1, https://github.com/TransDecoder/TransDecoder) and peptide sequences of the contigs’ longest open reading frames (ORFs) were clustered to 95% sequence similarity with cd-hit (version 4.8.1) (22).

Functional annotation of the longest ORFs included annotation by eggNOG-mapper (23), homology searches using DIAMOND BLASTp against the Swiss-Prot database (24), domain prediction using Pfam (25) and InterProScan (26, 27), and KEGG orthology assignment via KEGGREST (28) in R and GhostKOALA (29).

### Symbiont transcript quantification

To quantify the gene expression of *P. mandapamensis* in our three treatments, we aligned our reads against the assembled *P. mandapamensis* transcriptome using Salmon (30) in quasi-mapping mode. Transcript abundances were imported into R using the tximport package (31), with the “txOut” argument set to false so that the counts were summarized at the gene level.

### Differential gene expression and functional enrichment

All analyses were done in R version 4.5.0. To assess differences in expression patterns across the three treatments, we performed a principal component analysis (PCA) on regularized log transformed (rlog) counts resulting from the DESeq2 (32) differential expression analysis. We confirmed gene expression differences in the treatments with permutational multivariate analysis of variance (PERMANOVA) based on the Euclidean distances of the rlog counts using the vegan package adonis2 function (33). Pairwise comparisons were made between each treatment condition: light organ (LO) versus LSW media (LSW), LO versus seawater (SW), and LSW versus SW. Differentially expressed genes (DEGs) from our DESeq2 analysis were identified as those with an FDR adjusted *p* less than 0.05 and an absolute log_2_ fold-change value greater than 1. Gene Ontology (GO) and KEGG pathway enrichment analyses were performed on the set of differentially expressed genes using the clusterProfiler package (34). Overlap and expression of DEGs were calculated based on the absolute value of the shrunken log_2_ fold-change greater than 1 and an FDR *p* <0.05, and were visualized with CONTENTO (35). We mapped log_2_ fold-change values onto the enriched KEGG pathway diagrams highlighting upregulated and downregulated genes across conditions using the pathview package (36). Results were visualized with ggplot2 version 4.0.3 (37).

### Metabolic model

We built a metabolic model of the three treatments following the example in Jenior et al. (38). To perform the gapseq model step, we constructed an Instant Ocean (IO) and an LSW *in silico* media. The IO media was made up of the ingredients listed by the manufacturer. The LSW media was a combination of the LB media used by Tanaka et al. and the IO media (39). The metabolic models were built with RIPTiDe (version 3.4.81) with open exchanges and the singular constraint of the biomass objective function (38). The parsimonious flux analysis was guided by the transcript counts for each sample, the minimum fraction was set at 0.8, and the mean flux value for each reaction was calculated and reported (see Table S2).

## Results

### Transcriptome assembly

We obtained an average of 19.6 million high quality 150-bp paired-end reads per sample (for details see Table S3). A total of 175 million paired-end reads were assembled into a reference transcriptome consisting of 4,890 individual transcript sequences with a 99.7% BUSCO score. This transcriptome included of all the transcripts from the LSW media (LSW) and seawater (SW) samples, and the symbiont reads from the light organ (LO) samples. The transcriptome assembly has a median contig length of 898 base pairs (bp), an average contig length of 1,361 bp, an N50 of 1900 bp, and 42.02% GC content. Mapping of raw transcripts to the transcriptome resulted in an average mapping rate of 90% (Table S4). Of the 4,104 protein coding genes in the *P. mandapamensis* strain Ik8.2 (GCF_030685395.1) genome, 4,103 (99.9%) were represented by the mapped reads.

### Functional profile patterns

Gene expression patterns differed across the three contrasts, i.e. LO vs. LSW, LO vs. SW, and LSW vs. SW, with a total of 2,619 differentially expressed genes (DEGs) out of the 4,103 mapped genes. Comparisons of the upregulated DEGs in all three contrasts identified 336 DEGs upregulated only in the LO samples versus the SW samples, 150 DEGs upregulated only in the LSW samples versus the SW samples, 688 DEGs upregulated in the nutrient rich (LO and LSW) samples versus the SW samples, and 563 DEGs upregulated in the LO samples versus both the LSW and SW samples. Of these 563 DEGs unique to the LO samples, 144 were only upregulated in the LO samples versus the LSW samples indicating responses unique to the host environment. Taken together, these results suggest a very distinct transcriptional response by *P. mandapamensis* in the seawater versus when it is in a nutrient rich environment (LSW or LO) as well as when it is associated with the host’s light organ (Fig. 1a).

**Figure 1.**
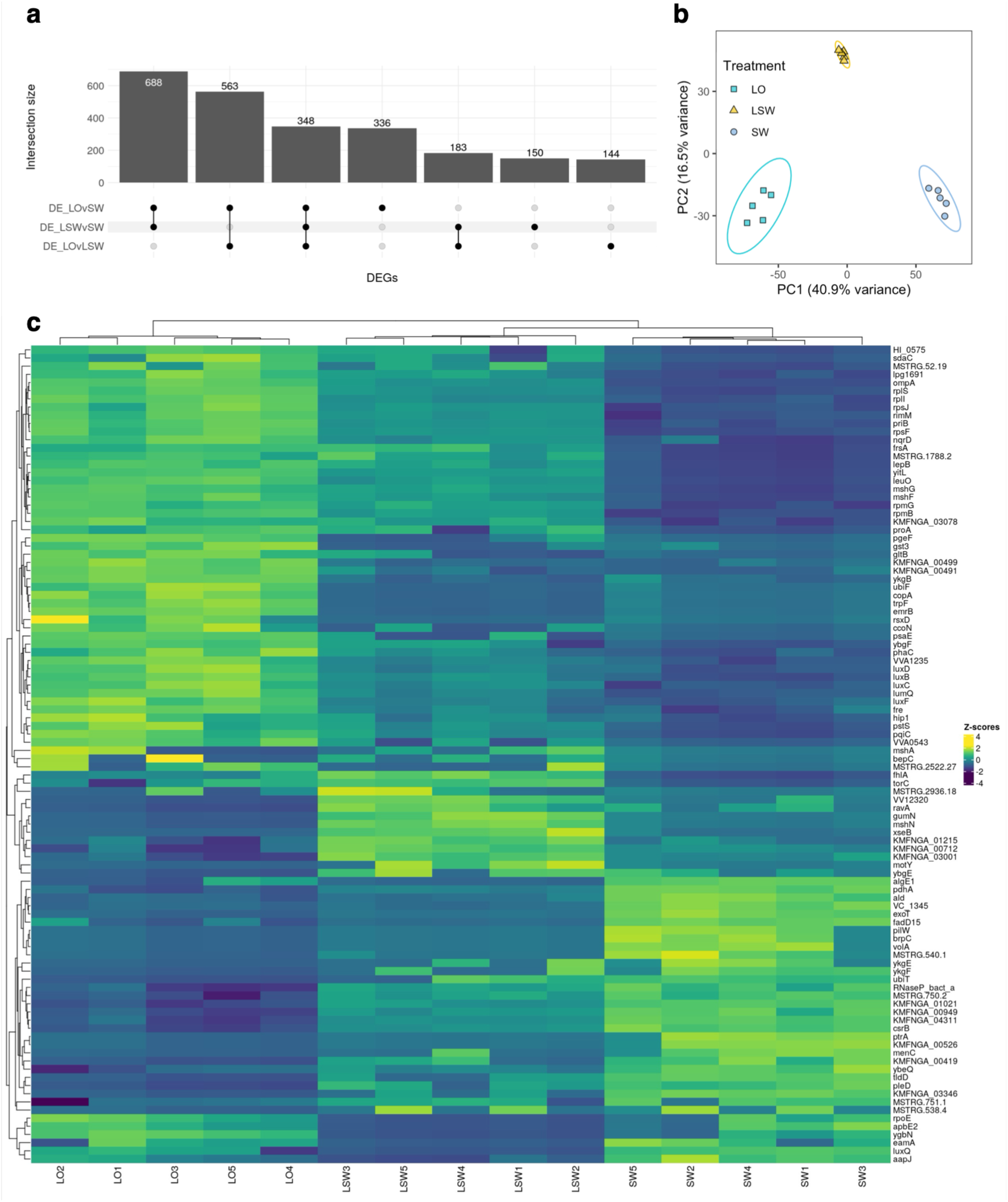
LO, LSW, and SW samples display distinct gene expression patterns. (**a**) The largest overlap in number of significantly upregulated genes was found between the LO and LSW samples when compared to the SW samples, followed by the comparisons of the LO samples to both the LSW and SW samples. Most of the differentially expressed genes (DEGs) in common across all three contrasts were also found in the LO versus SW contrast suggesting these two environments may exert the most influence on changes in gene expression. The set sizes for each contrast were as follows: 1052 DEGs in the LO versus SW contrast, 723 genes in the LSW versus SW contrast, and 735 in the LO versus LSW contrasts. The barplots represent the number of overlapping DEGs across the indicated contrasts. Only DEGs with a shrunken log_2_ fold change value greater than 1 and an FDR adjusted *p* less than 0.05 were included in this set analysis. (**b**) The light organ (LO), LSW and seawater (SW) samples have distinct gene expressions (PERMANOVA R^2^ = 0.569, *p* = 0.001) with the LO samples presenting heterogenous group dispersion and greater distance from the cluster’s median than both the LSW and SW samples (betadisper distances from the median: LO = 62.86, LSW = 48.73, SW = 52.31, TukeyHSD padj: LSW-LO = 0.0053, SW-LO = 0.03147, SW-LSW = 0.5938 ). Principle component analysis of regularized log transformed counts resulting from differential expression analysis. Samples are colored and shaped by treatment and ellipses represent the 95% confidence interval. (**c**) A heatmap of the top 100 DEGs across all samples present clear grouping of the three treatments (LO, LSW, and SW) with the most DEGs showing opposing expression between the LO and SW samples. The heatmap is colored according to the Z-scores per DEG across samples, and genes are labeled according to the gene name in the manual annotation of the transcriptome (see Supplementary Table 5 and 6).

A principal component analysis (PCA) of the functional profiles of samples associated with the light organ, seawater, or LSW media further supported the unique responses to each treatment. In the PCA, each treatment clustered distinctly from the others (PERMANOVA R^2^ = 0.569, *p* = 0.001; Figs. 1b and S1). Both the SW and LSW samples displayed heterogenous dispersion when compared to the LO samples which had a greater distance from the cluster’s median than the SW and LSW samples (betadisper distances from the median: LO = 62.86, LSW = 48.73, SW = 52.31, TukeyHSD padj: LSW-LO = 0.0053, SW-LO = 0.03147, SW-LSW = 0.5938; Figs. 1b and S1). These results suggest that *P. mandapamensis* expresses a unique combination of the genes required for survival and growth within the light organ and free-living in minimal (SW) or enriched (LSW) nutrient environments, but this gene expression pattern is most variable in the LO samples compared to the SW and LSW samples.

The light organ and free-living stages of the *P. mandapamensis* facultative lifestyle present unique challenges. When comparing enriched (LSW and LO) versus low nutrient (LSW) conditions, genes related to bioluminescence, modulation of host immune responses, growth, and enriched nutrition were upregulated in the LO and LSW samples relative to the SW samples (Fig. 2). Genes related to oxygen limitation were solely upregulated in the host environment (LO). In contrast, genes involved in the degradation of branched-chain amino acids (valine, leucine, and isoleucine) and aromatic amino acids (tyrosine and phenylalanine) pathways, nutrient scavenging, motility, and biofilm formation were upregulated in the SW treatments compared to the host LO. (Fig. 2). These shifts in metabolic strategy represent the mechanisms by which *P. mandapamensis* populations grow and persist in their constantly changing environments.

**Figure 2.**
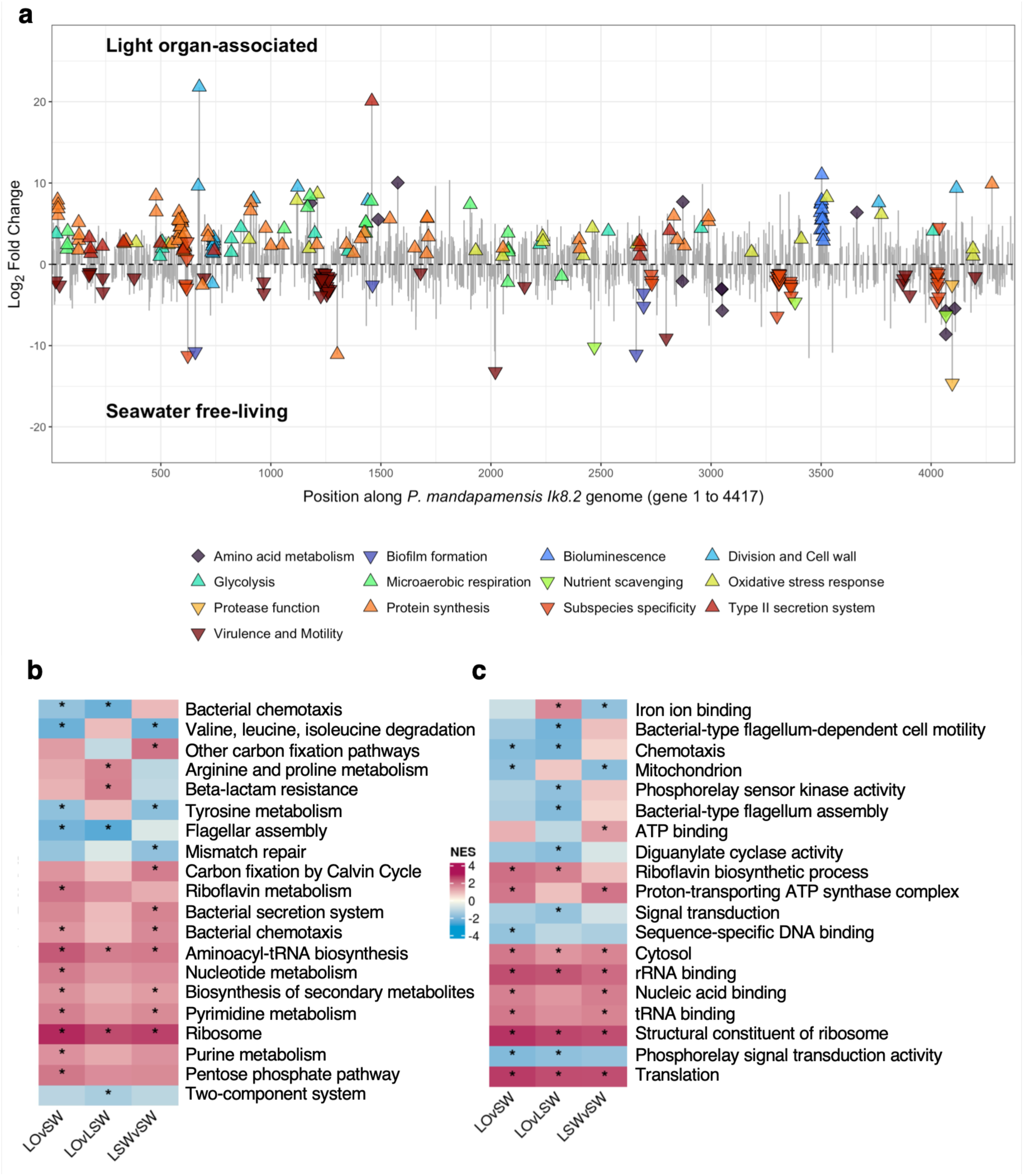
Each treatment environment elicits the use of unique combinations of metabolic pathways. (**a**) Differentially expressed genes (DEGs) involved in bioluminescence, stress response, microaerobic respiration, glycolysis, and type II secretion system were upregulated in the LO samples while genes involved in virulence and motility, biofilm formation, nutrient scavenging, subspecies specificity of the host to *P. mandapamensis*, and amino acid degradation were upregulated in the SW samples. Genes are arranged on the x-axis according to their position on the P. mandapamensis Ik8.2 genome with genes 1 to 3024 corresponding to chromosome 1, genes 3025 to 4372 corresponding to chromosome 2, and genes 4373 to 4417 corresponding to the plasmid. (**b**) The KEGG metabolic pathways that were significantly enriched (FDR adjusted *p* < 0.05) in at least one contrast. The heatmap is colored by the normalized enrichment score (NES) for each pathway with stars denoting significance in the selected contrast. (**c**) The GO categories that were significantly enriched (FDR adjusted *p* < 0.05) in at least one contrast. The heatmap is colored by NES with stars denoting significance in the selected contrast.

### Bioluminescence regulation

An increased requirement for light production when associated with the *Siphamia* host light organ was supported by the upregulation of all 13 genes in the *lux-rib* operon responsible for bioluminescence in *P. mandapamensis* in the LO samples (Figs. 1c and 2a). The *ribABEH* operon genes responsible for supplying the flavin mononucleotide substrate required for the luciferase reaction were all upregulated in the LO samples compared to the LSW and SW samples (40). The *luxA* and *luxB* genes, which encode the luciferase enzyme, the *luxC* and *luxE* genes, which are involved in the synthesis of the luciferase substrate, *luxF,* which increases the intensity of the bioluminescence by binding an inhibitory molecule, and *luxG,* which provides the reduced flavin mononucleotide cofactor required for the luciferase reaction, were all upregulated in the LO samples relative to the SW and LSW samples (41; Figs. 1c and 3a). In contrast, only a portion of these genes (*lumP, lumQ, luxB, luxC, luxD, luxF, luxG,* and *ribH*) had greater expression in the LSW samples than the SW samples. Taken together, these results suggest a strong shift towards increased bioluminescence of *P. mandapamensis* in the *Siphamia* light organ.

**Figure 3.**
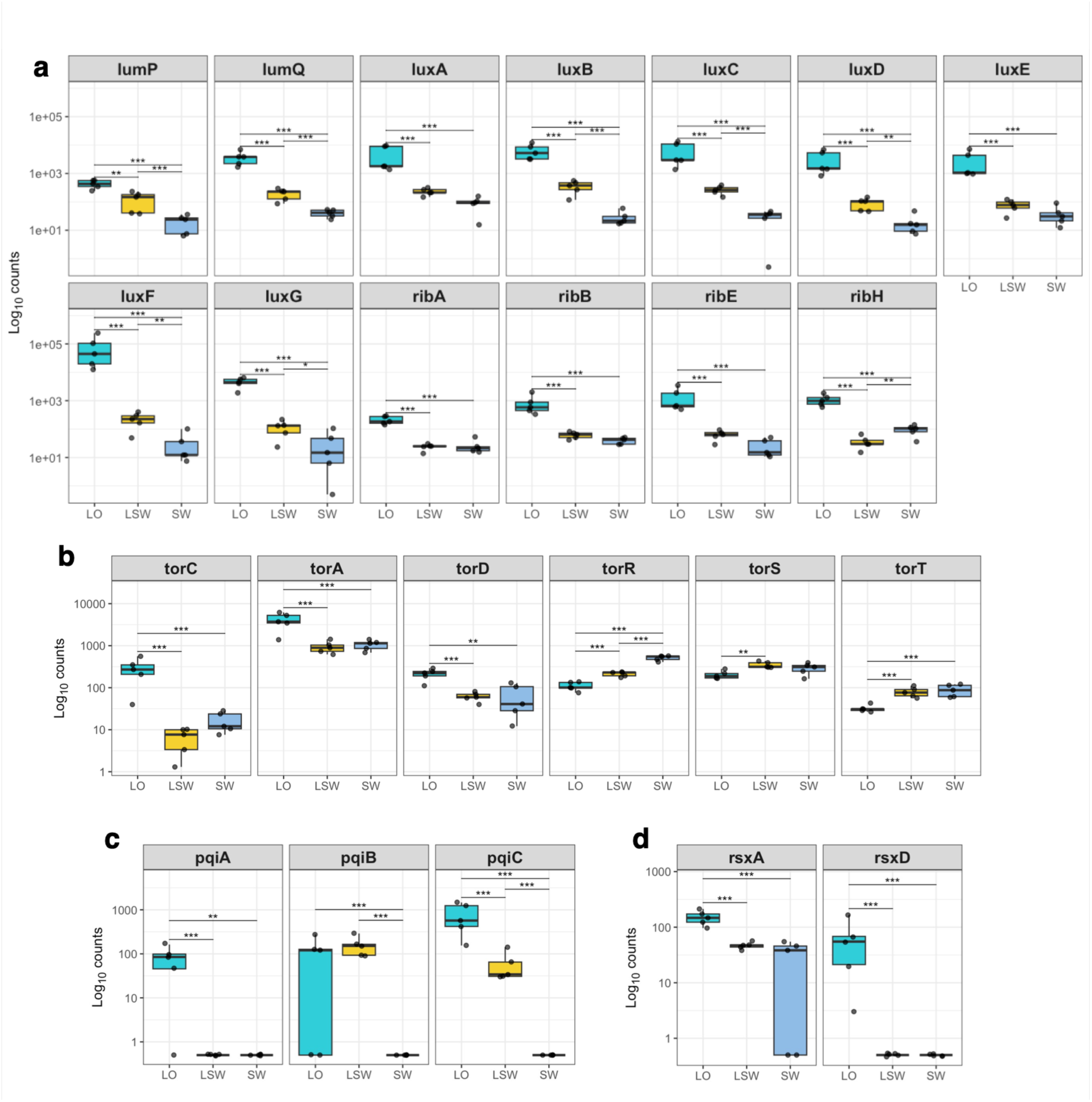
DESeq2 normalized counts of differentially expressed genes involved in bioluminescence, microaerobic respiration, protection, and growth. (**a**) Normalized counts of the *lux-rib* operon show increased expression and consequently bioluminescence in the LO samples relative to the LSW and SW samples. (**b**) The *torCAD* and regulatory *torRST* operons were upregulated and downregulated, respectively, in the LO samples suggesting *P. mandapamensis* utilization of TMAO anaerobic respiration. (**c**) The *pqiABC* operon was highly expressed in the LO and LSW samples relative to the SW samples indicating increased requirement for phospholipid movement between the inner and outer membranes in high nutrient environments. (**d**) Two genes associated with protection from reactive oxygen species had higher expression in the LO samples relative to the LSW and SW samples. Boxplots are colored by treatment and individual points denote replicates in each treatment. Significance corresponds to the DESeq2 analysis adjusted p-value.

### Evidence of microaerobic respiration

Our results suggest that symbiotic *P. mandapamensis* may be experiencing low oxygen concentrations within the light organ. Gene *ccoN*, a cytochrome-c ccb3-type oxidase often used in low oxygen conditions due to its higher affinity to oxygen than the common aa3-type oxidases was upregulated in the LO samples (42). Additionally, *frsA*, referred to as the “fermentation/respiration switch protein” in *E. coli* and commonly downregulated in aerobic conditions was upregulated in the LO samples supporting the possibility of lower oxygen availability for respiration in the host light organ (43). The upregulation of the *torCAD* operon, which encodes the trimethylamine N-oxide (TMAO) anaerobic respiration system, and downregulation of the *torRST* operon, which encodes the regulatory proteins that bind, sense, and regulate the cellular response to TMAO, suggest that TMAO may serve as an electron acceptor in *P. mandapamensis* anaerobic respiration (44, 45; Figs. 2a and 3b). However, the upregulation of *ubiF*, which encodes a protein involved in the aerobic biosynthesis of ubiquinone, in the LO samples suggests that the *P. mandapamensis* cells can use available oxygen molecules, even if present at a lower concentration, for respiration (46; Figs. 1c and 2a). Oxygen uptake was predicted to be greater in the LO samples than the LSW and SW samples (Fig. 4) suggesting high availability of oxygen, but the upregulation of the *lux-rib* operon and the increased affinity of luciferase to oxygen compared to common cytochrome oxidases suggests that the oxygen available for respiration may be limited within the host’s light organ (47).

**Figure 4.**
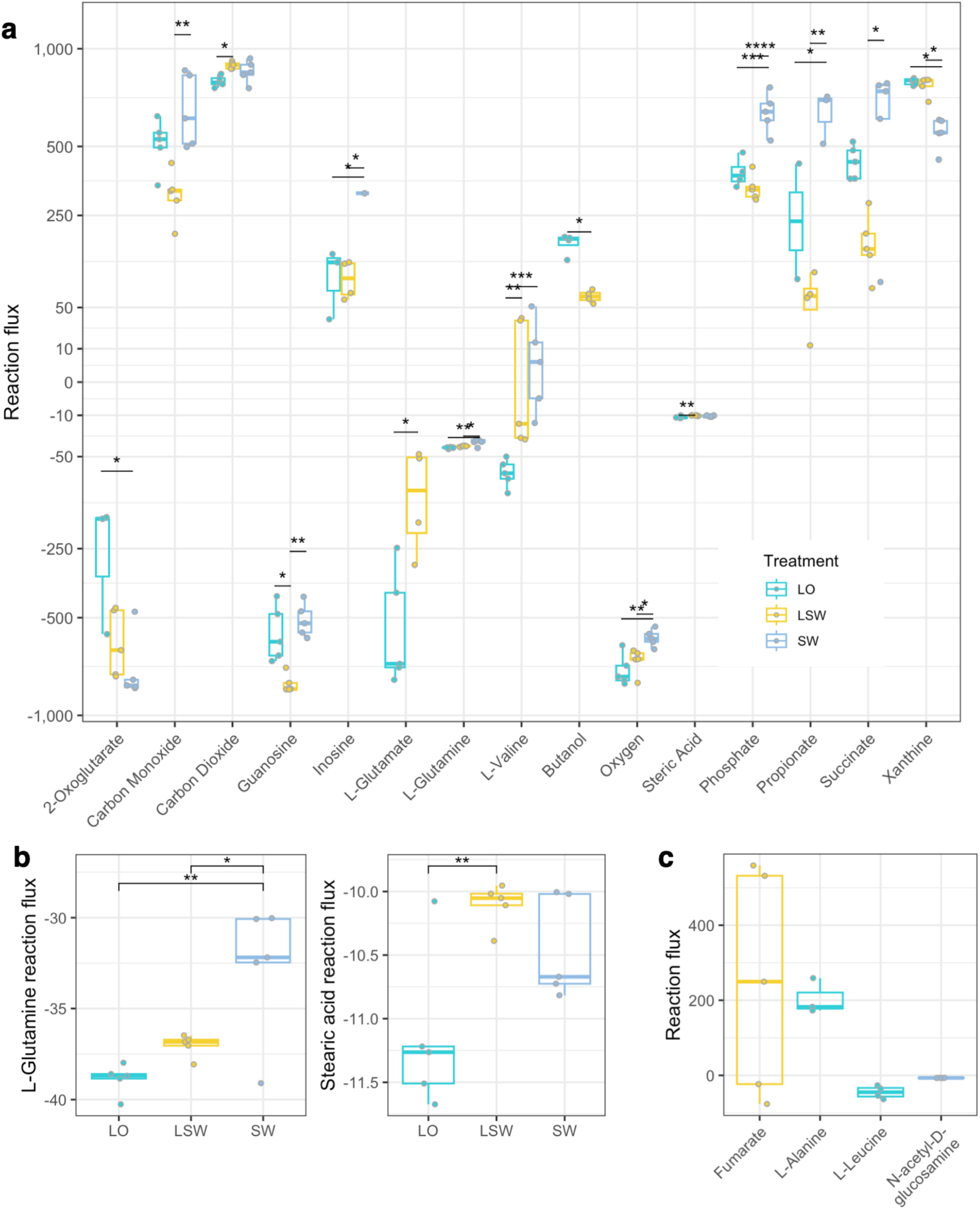
Metabolic model of *P. mandapamensis* predicts diverse utilization of metabolites according to treatment. (**a**) The RIPTiDe metabolic model predicted increased uptake of the amino acids glutamate, glutamine, and valine, along with oxygen, and stearic acid in the LO samples relative to the LSW and SW samples. In contrast, the SW samples were predicted to secrete more carbon monoxide, inosine, valine, phosphate, propionate, and succinate than the LO and LSW samples. (**b**) A zoomed in version of the L-glutamine and stearic acid reaction flux differences between the three treatments. (**c**) Four metabolites, including fumarate, alanine, leucine, and N-acetyl-D-glucosamine, were predicted as either secreted or taken up by individual treatments. Specifically, only LO samples were predicted to secrete alanine and uptake leucine, while SW samples were the only ones to uptake N-acetyl-D-glucosamine, and LSW samples were the only ones to either uptake or secrete fumarate. Boxplots are colored by treatment with points indicating the reaction flux for individual samples within the treatment group for each metabolite. Only metabolites with significantly different reaction fluxes or unique reaction fluxes are depicted. Significance was calculated with an ANOVA and Tukey HSD tests or Kruskal–Wallis and Dunn’s tests for the parametric and non-parametric reaction flux data, respectively.

### Heightened stress response in the light organ

Within the host, *P. mandapamensis* may be experiencing higher stress as it interacts with the host immune system and reactive oxygen species (ROS) (Figs. 1c and 2). Upregulation of *emrB* and *tolC* along with high expression of *emrA* encode for a tripartite efflux system first identified in *E. coli* that actively exports antimicrobial compounds, metabolites, and other toxic compounds from the cell protecting it from attacks by the host immune cells (48). *Photobacterium mandapamensis* likely garners protection from high concentrations of intracellular copper, a common antibacterial compound utilized by the host immune system, through *copA*, a copper-exporting P-type ATPase which was upregulated in the LO samples (49). Resistance to other antimicrobial peptides and maintenance of *P. mandapamensis* cell membranes may be provided by a *lysR*-family global transcriptional regulator, *leuO*, that was also upregulated in the LO samples and is thought to control responses to host-associated stress (50). Upregulation of genes associated with cell envelope maintenance may also be a strategy for surviving the host immune response. The *pqiABC* gene operon, a trans-envelope system that facilitates phospholipid movement between the inner and outer membranes (51), was upregulated in the LO (Fig. 3c). Additionally, upregulation of a type I signal peptidase, *lepB*, associated with the maturation of envelope factors and periplasmic and outer-membrane proteins, along with a peptidoglycan quality control enzyme, *pgeF*, in the LO samples also supports the increased care of the symbiont’s cell envelope while inhabiting the host light organ (52, 53).

In addition to the immune system response, the network of capillaries that run through the *Siphamia* light organ, and metabolism of host cells may contribute to an increase in ROS (9). Glutathione is an antioxidant vital to cellular detoxification (54). Glutathione S-transferase, *gst3*, which conjugates reactive species protecting the cell from oxidative damage was upregulated in the LO (55; Fig. 1c). Furthermore, protection against superoxide and nitric oxide has been linked to the expression of the *rsxABCDGE* operon, of which *rsxA* and *rsxD* were also upregulated in the LO samples (56; Fig. 3d). Taken together, the increased expression of these genes suggests *P. mandapamensis* experiences increased stress in the light organ due to host immunity and ROS.

### Growth and nutrition are enriched in the light organ

The decreased expression of genes related to nutrient scavenging and increased expression of many genes involved in the ribosome and aminoacyl-tRNA biosynthesis KEGG pathways in the LO and LSW samples suggest an increase in nutrient availability and growth within the host light organ when compared to seawater (Figs. 2 and S2-S3). Additionally, *phaC*, a PHA synthase used to store excess carbon in the form of PHA within the cell was upregulated in the LO samples (57; Fig. 1c). Uptake of amino acids across the cell membrane of *P. mandapamensis* in the LO samples was also supported by the upregulation of genes such as *sdaC*, a serine transporter (58), *gltB*, a glutamate synthase (59), and *proA*, a glutamate-5-semialdehyde dehydrogenase (60) along with the predicted increased uptake of glutamate, glutamine, and valine in the metabolic model. In contrast, genes related to degradation of high-molecular weight proteins, including *ptrA* and *tldD* (61, 62), and the release and uptake of fatty acids from the environment, specifically *volA* and *fadD* (63, 64), were downregulated in the LO and LSW samples and upregulated in the SW samples (Figs. 1c and 4). Taken together, these results suggest that the light organ environment provides the nutrition required for robust growth.

### Symbiont cell division may be limited in the light organ

Though genes required for growth were upregulated in the light organ, there was a unique pattern of expression within the division and cell wall (*dcw*) gene cluster of *P. mandapamensis* (Fig. 5a). This highly conserved bacterial gene cluster is responsible for synthesizing peptidoglycan precursors and cell division (65). All the genes in the *dcw* cluster were upregulated in the enriched (LO and LSW) samples when compared to the low nutrient (LSW) samples except for *mraZ, mraW,* and *ftsI* and *ftsW.* The *mraZ* and *mraW* genes encode transcriptional regulators, *ftsI* codes for a cognate transpeptidase involved in septal peptidoglycan synthesis, and *ftsW* is required to recruit *ftsI* to cell division sites. Of these genes, only *ftsW* was downregulated in the LO samples compared to both the LSW and SW samples. The LSW samples had greater expression of *ftsI* and *mraW* and *mraZ* was similarly expressed across all three treatments (Fig. 5b). Depletion of *ftsW* has been linked to decreased cell division in *E. coli* suggesting that *P. mandapamensis* cell division may be limited when it is associated with the host light organ (66).

**Figure 5.**
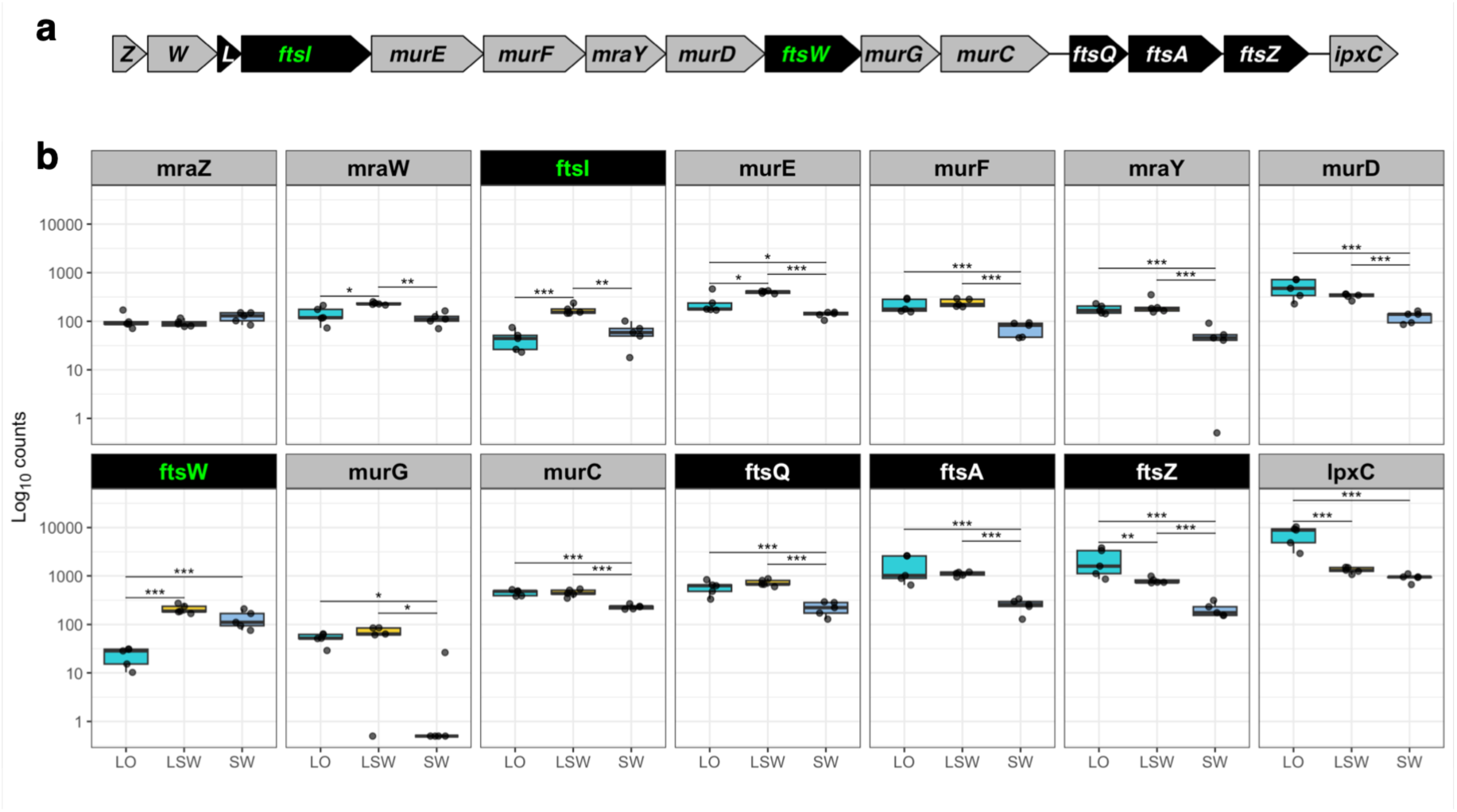
***FtsW*, a gene required for recruitment of *ftsI* and cell division, and consequently *ftsI* were downregulated in the LO samples while the rest of the division and cell wall gene cluster remained upregulated in the LO and LSW samples.** (**a**) The content and synteny of the *dcw* cluster in *P. mandapamensis* Ik8.2. (**b**) The DESeq2 normalized counts for each gene in the *dcw* cluster trended higher in the nutrient rich environments (LO and LSW) except for *ftsW,* which had lower expression in the LO samples than both the LSW and SW samples. Transcript counts for the gene *ftsL* were too low to be retained in the DESeq2 analysis and so were not included in this figure. Boxplots are colored by treatment and individual points indicate replicates in each treatment. Significance corresponds to the DESeq2 analysis adjusted p-value. Genes responsible for cell division are highlighted in black while genes responsible for cell wall synthesis are highlighted in grey. The cell division genes with lower expression in the LO samples are highlighted with green font.

### Motility, chemotaxis, and biofilm formation decreases within the light organ

Expression of genes involved in motility were downregulated in the light organ compared to seawater (Fig. 4). The gene encoding for the structural protein of the flagellar filament (integral to the function of flagella), *fliC*, was downregulated in the LO samples. Genes *flrC*, a response regulator for Class III flagellar system genes, and *pilH*, a CheY-like response regulator, vital to *P. mandapamensis* locomotion were also downregulated in the LO samples. Additionally, most of the genes associated with the KEGG bacterial chemotaxis pathway were downregulated in the LO (Fig. 2 and S4) except for *cheA* and *cheY,* two proteins that work in tandem to receive and transduce sensory information to the cell (67). Genes required for biogenesis of the Type IV pili (commonly considered virulence factors) and biofilm formation, specifically the genes *mshA, mshB, mshF,* and *mshG*, were upregulated in the LO, but *pilW*, required to assemble and stabilize the Type IV pili, was downregulated in the LO suggesting these genes are more likely associated with biofilm formation and adherence to the surfaces of the light organ (68-70; Fig. 1c).

### Specificity genes have lower expression in LO samples

Two recent studies have identified groups of genes distinct between the two subspecies of *P. leiognathi*, i.e. *P. leiognathi* subsp. *leiognathi* and *P. leiognathi* subsp. *mandapamensis* (71, 72). One of these groups was a cluster of genes, specifically *gspC, gspD, gspJ, gspK, gspL*, and *gspM*, associated with the type II secretion system in *P. mandapamensis*. Of these genes, *gspD, gspK,* and *gspM* were downregulated while *gspL* was upregulated in the LO samples. Another cluster of genes associated with the biosynthesis of exopolysaccharides and analogous to the *syp* locus in *V. fischeri*, was downregulated in the LO samples. In this same study, four other gene groups were identified as distinct to *P. mandapamensis*, all of which were also downregulated in the LO samples, suggesting their role may not be vital after the symbiosis has been established in an adult host light organ (Fig. 2).

### Differences in expression between LO and LSW samples

The LO and LSW treatments served to compare nutrient-rich versus nutrient-scarce (SW) environments. However, although both LO and LSW treatments likely provided the *P. mandapamensis* cells with greater availability of nutrients than the SW treatment, there were several differences in gene expression that could not be linked only to enriched nutrition. Genes linked to light production, protection from ROS, and low oxygen respiration were downregulated in the LSW samples compared to the LO samples. The genes *luxA*, *luxD*, *ribA*, *ribB*, and *ribE* were all downregulated in the LSW samples compared to the LO samples and were similar in expression to the SW samples indicating the increased importance of light production for cells abiding within the host and not just in response to increased nutrient availability (Figs. 1c and 3a). Genes associated with protection from oxidative stress, such as *rsxA, rsxD,* and *ykgB,* a gene required for survival of reactive chlorine stress, were downregulated in the LSW samples compared to the LO samples (73, 74; Figs. 1c, 3c and 6a). Genes implicated in protection from host derived antimicrobial peptides, such as *copA*, *emrB*, *pqiA*, and *pqiC*, and genes involved in microaerobic respiration, such as *ccoN* and *ubiF* were downregulated in the LSW samples (Figs. 1c, 3b and 6a). Another operon encoding an ubiquinol oxidase predominant in lower oxygen conditions, the *cydABX*-*ybgE* operon, was equally expressed in the LO and LSW samples except for *cydB* and *ybgE*, which were upregulated and downregulated in the LO samples compared to the LSW samples, respectively (75; Figs. 1c and 6c).

**Figure 6.**
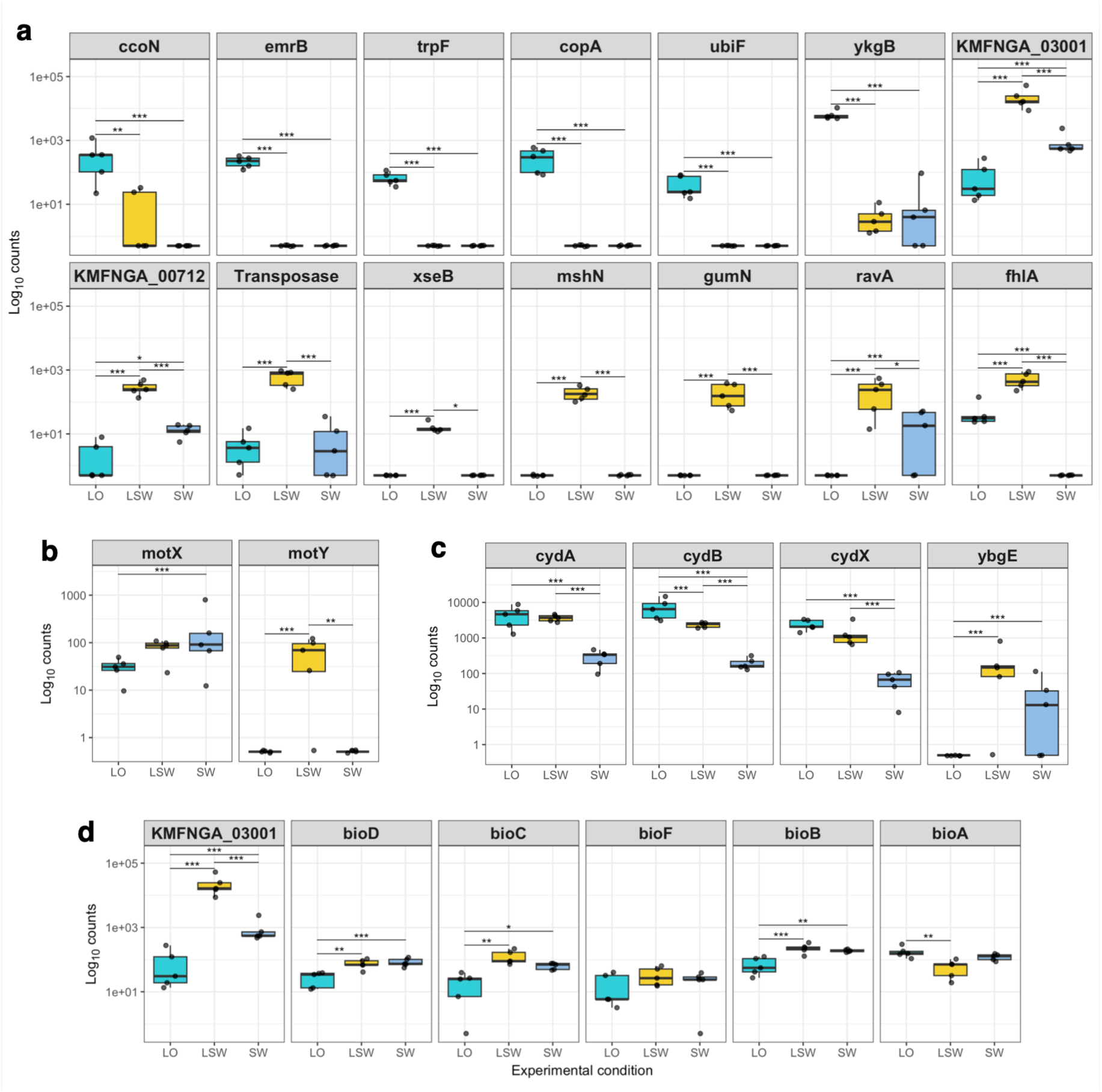
DESeq2 normalized counts of genes with contrasting expression in the LO and LSW samples. (**a**) Normalized counts genes with high differential expression between the LO and LSW samples. Genes involved in oxidative stress and microaerobic respiration were upregulated in the LO samples while genes involved in anaerobic respiration and host colonization were upregulated in the LSW samples. (**b**) The genes, *motX* and *motY*, that stabilize and integrate the flagellar motor into the cell envelope have higher expression in the LSW samples. (**c**) The cydABX-ybgE operon shows unique expression between the LSW and LO samples, with the genes encoding the cytochrome bd-I ubiquinol oxidase upregulated in the LO samples while *ybgE* is upregulated in the LSW samples. (**d**) The biotin biosynthesis operon, except for *bioF* and *bioA*, along with a gene encoding a hypothetical protein (KMFNGA_03001) were upregulated in the LSW samples compared to the LO samples. Boxplots are colored by treatment and individual points denote replicates in each treatment. Significance corresponds to the DESeq2 analysis adjusted p-value.

In contrast, genes involved in anaerobic respiration, cell division, host infiltration, and biotin biosynthesis were upregulated in the LSW samples compared to the LO samples. A transcriptional activator involved in forming the formate hydrogenlyase complex that ferments formate in an acidic environment, *fhlA*, was upregulated in the LSW samples suggesting the cells may be experiencing some anaerobic niches and lower pH within the LSW media (76; Figs. 1c and 6a). Genes encoding for exopolysaccharide production, (*gumN*), DNA mismatch repair (*xseB*), type IV pili biogenesis (*mshN*), and flagellar rotor stabilization (*motY*) were all upregulated in the LSW samples compared to the LO and SW samples (68, 77-79; Figs. 1c and 6a-b). Upregulation of AAA+ ATPase, annotated as *ravA*, implicated in successful colonization and proliferation within a host, and the entire *fts* locus suggest that *P. mandapamensis* in LSW samples are primed for establishment and growth within the host (66, 80; Figs. 1c and 6a). Lastly, a hypothetical protein, KMFNGA_03001, along with the adjacent biotin biosynthesis operon were highly expressed in the LSW versus the LO samples (Fig. 6d). Taken together, these results suggest LSW elicits a response in *P. mandapamensis* that is unique from the response to high nutrients in the host environment.

## Discussion

To survive and grow in dynamic environments, facultative symbionts must retain flexibility in their transcriptional responses to external conditions. This holds true for *P. mandapamensis* as it transitions from a planktonic state in the open ocean to a symbiotic state within the *Siphamia* light organ. In this study, we found that gene expression patterns of *P. mandapamensis* in a host-associated versus nutrient-poor and nutrient-rich planktonic states were clearly distinct. Our results suggest that genes involved in capitalizing on available nutrients for growth and biosynthesis, bioluminescence, and modulation of host immune responses were highly utilized in the more nutrient-rich LO and LSW treatments. In contrast, genes involved in nutrient scavenging, degradation of certain branched-chain and aromatic amino acids, biofilm formation, and motility were vital to survival in the SW treatments. We also found that several genes involved in microaerobic respiration were highly utilized in the LO samples compared to the LSW and SW samples. Taken together, these results depict distinct metabolic requirements in the planktonic and symbiotic states of *P. mandapamensis* indicating that persistence in these changing conditions requires flexibility in the symbiont’s gene expression.

In contrast to the *V. fischeri* and the Hawaiian bobtail squid symbiosis, where light is controlled by symbiont density and symbiont populations are managed by a daily purge of the light organ inhabitants (81), *Siphamia* hosts maintain a large population of symbiotic *P. mandapamensis* cells (∼10^8^) within their light organs and regularly expel a portion of the population throughout the day (8). We found increased expression of genes in the ribosome and aminoacyl-tRNA pathways of *P. mandapamensis* within the light organ, both required for increased growth and protein synthesis. This dense symbiont population ensures maximal luminescence of the host’s light organ, which was supported by the upregulation of the *lux-rib* operon in the light organ. Interestingly, although cellular growth was supported by our findings, we found evidence pointing to a decrease in cell division within the host. The downregulation of *ftsW* and *ftsI*, which is required for the development of the septal wall and separation of two sister cells, suggests symbiotic cells may not divide within the light organ as they normally would in their planktonic state (66). This could be similar to the terminal differentiated state induced by some legume species on their endosymbiotic *Rhizobium* bacteria inhabiting their root nodules, which has been suggested as host optimization of nitrogen production (82). Similarly, the palm weevil regulated the location and number of its endosymbiont, *Nardonella,* via inhibition of its cell division with the antimicrobial peptide-encoding gene coleoptericin-A (83). For two bacterial sister cells to divide, various division proteins must be recruited to the division site. Genes encoding these proteins, specifically *ftsA, ftsH, ftsQ,* and *ftsZ*, were all upregulated in the LO samples, except for *ftsW* and *ftsI.* Studies have found that inactivation of either *ftsW* or *ftsI* leads to continued elongation but blocked division of cells and that *ftsW* is required for the recruitment of *ftsI* to the cell division sites (66, 84). *Siphamia* hosts may be controlling symbiont population density and light production by arresting *P. mandapamensis* cell division, inducing elongation of the symbionts’ cells, and greater light production due to increased gene copies and cell volume.

*Photobacterium mandapamensis* inhabits the light organ at much higher concentrations than they are found within the seawater. This large population likely consumes high concentrations of oxygen quickly to provide the light its host requires. As a facultative anaerobe that grows quickly in the presence of oxygen, *P. mandapamensis* is well-equipped to handle fluctuating environmental oxygen concentrations (85). Bacterial luciferase has a 4-5 times higher affinity to oxygen than the cytochrome-c aa3-type oxidases that drive aerobic respiration (47). To compete with the high oxygen affinity of luciferase, we found that *P. mandapamensis* in the LO increased the expression of *ccoN*, a cytochrome-c ccb3-type oxidase with a higher oxygen affinity than the aa3-type oxidases (42). In addition, the symbionts in the LO exhibited upregulation of the *frsA* gene, which facilitates the switch from aerobic to anaerobic respiration and frequently has higher expression in lower oxygen conditions (43). Genes related to the utilization of TMAO, which is commonly found in teleost fish muscle tissue where it is used to match the osmotic pressure of the fish’s environment, as an electron acceptor used in anaerobic respiration were also upregulated in the LO samples (86). Previous work has found that *P. leiognathi* and *V. fischeri* have high TMAO reductase activity in microaerobic conditions, supporting our findings (85). This may be a strategy that allows for oxygen to preferentially be used for light production while TMAO is used as a terminal electron acceptor in respiration. It is likely the LO samples do have access to low levels of oxygen for respiration since *ubiF*, a gene involved in the biosynthesis of ubiquinone under aerobic conditions, is upregulated in the LO samples, supporting the possibility of microaerobic niches within the light organ. Similar evidence has been found in the *V. fischeri*-bobtail squid symbiosis where the physiology of the symbiotic cells points to anaerobic respiration induced by limited oxygen availability (87). Oxygen limitation may lead to less efficient symbiont respiration, but the dominant uptake of oxygen by luciferase may also protect the symbiotic cells from the adverse effects of ROS (88).

Although there are no direct measurements of oxygen concentrations in the siphonfish gut, studies have found that the oxygen level within the mammalian gut is dynamic. These dynamic oxygen levels lead to changing concentrations of ROS, nitric oxide, and hydrogen sulfide produced by the host and other microbes in the gut (89). Since the light organ forms from gut epithelial tissue, it is possible that this also occurs within the light organ. Additionally, the innate immune response of most animal hosts involves the production of ROS along with attacks by host immune cells and membrane attack complexes (89, 90). Teleost fish have several Toll-like receptor 5 (TLR5) proteins which recognize bacterial flagellin and function in the fish innate immune response (91). These recognition proteins trigger a response that results in the production of hydrogen peroxide and superoxide anion, ROS that damage bacterial cells resulting in the production of toxic aldehydes like formaldehyde (89).

In the light organ, we observed an increased expression of genes, including the *lux-rib* operon, that protect the symbiont from ROS and the host immune system responses. In the *Vibrio-*squid symbiosis, local low oxygen conditions in the light organ resulting from bioluminescence not only reduce ROS generated by the host but also induce exocytosis of host epithelial cells making their nutrients available to the symbiont (88). Upregulation in the LO samples of a glutathione S-transferase, *gst3*, may also protect the symbiont from ROS damage by conjugating the ROS molecule to glutathione thereby detoxifying the cell (54, 55). Ubiquitous in most gram-negative bacteria, glutathione not only protects from oxidative stress, but also low pH and osmotic stress (92). Future work characterizing the internal environment of the light organ would increase our understanding of the role of this protein in the *Siphamia-P. mandapamensis* symbiosis. The gene *soxR,* activated by the presence of superoxide and nitric oxide compounds, is returned to its reduced state via the activity of the *rsxABCDGE* operon in *E. coli* (56). Increased expression of *rsxA* and *rsxD* in the LO samples suggests that this operon may be playing a similar protective role for the symbiont in the host light organ. Oxidative stress in the light organ is supported by the upregulation of these genes, but it is not the only source of stress these symbiotic cells experience. Along with oxidative stress, *P. mandapamensis* must contend with the host immune response to maintain a stable association with the host light organ cells.

The host immune system utilizes microbe-associated molecular patterns (MAMPs) and the release of antimicrobial peptides to recognize and regulate its symbiotic populations (93, 94). These antimicrobial peptides target and destroy microbial cell walls. To counteract the effect of these defenses, symbiotic *P. mandapamensis* likely focuses its energy on cell envelope maintenance, efflux of toxic molecules, and reduction of MAMP traits. In the LO samples, upregulation of the *pqiABC* gene operon, which codes for a trans-envelope system that moves phospholipids to where they are needed in the outer and inner membranes, is one such protective response (51, 95). The lysR-family global transcriptional regulator, *leuO*, also upregulated in the LO samples, has been found to decrease the negative charge of the cell envelope in *V. cholerae* granting it resistance to cationic antimicrobial peptides (50). Upregulation of a copper-exporting P-type ATPase, *copA*, in the LO samples may also protect the symbiotic cells from increases in intracellular copper which is abundant in the ceruloplasmin proteins highly present in vertebrate plasma (96). A study of *copA V. fischeri* mutants found that the mutants struggled to establish in the bobtail squid light organ, suggesting the ability of the symbiont to protect itself from copper toxicity is vital to the symbiosis (97). An increased investment in type I signal peptidase, *lepB*, and quality control of peptidoglycan synthesis by *pgeF* in the LO samples support the symbiont’s need to repair and maintain its cell envelope in response to conditions within the host light organ (52, 53). In *E. coli*, peptidoglycan editing factor mutants present with altered cell morphology, reduced synthesis of peptidoglycan, and increased sensitivity to β-lactam (53). These defenses allow for the persistence and establishment of *P. mandapamensis* in the *Siphamia* light organ despite the host’s robust immune system responses.

Another way in which *P. mandapamensis* evades its host’s immune response is by decreasing its own MAMPs, such as the expression of biofilm, motility, and chemotaxis genes (91, 98). Motility genes have been implicated in the trigger of the host immune system and so reduced expression of these genes may help the symbiont evade detection by the immune system. Specifically, genes involved in flagellar assembly and function have been shown to trigger the immune response of the host (91). In *Vibrio cholerae*, *flrC* mutants colonize the gut of their hosts while inducing lower disease symptoms than their wildtype counterparts (99). The structural protein of flagellin, *fliC*, is required for cellular motility and is involved in protein secretion by the type III secretion system, virulence, and growth in gram-negative pathogens such as *Edwardsiella tarda* (100). A CheY-like response regulator, *pilH* and *pilW*, both encoding proteins vital to type IV pilus biogenesis, structure, and function, (70, 101), twitching motility, and adherence to host cells has been shown to provoke host immune defenses (102). These four genes were downregulated in the LO samples implicating them in the role of evasion from host defenses.

Biofilm associated molecular patterns have also been found to trigger host immune responses, however, we found that four genes involved in biofilm formation (*msha, mshB, mshF*, and *mshG*) were upregulated in the LO samples (68, 98, 103). These genes may be used by the symbiont to adhere and establish on the host cells of the light organ. Downregulation of the chemotaxis pathway in the LO samples may also contribute to this evasion strategy, although there is evidence that symbiotic *P. mandapamensis* continue to receive and transduce sensory signals within the light organ since the chemotaxis genes, *cheA* and *cheY*, remained upregulated in the LO samples (67). It is possible that although motility genes are downregulated in the symbiotic state, these chemotaxis genes may be required for the symbiont to respond to host chemical signals within the light organ (104).

Despite the added oxidative and host immune response stressors of the light organ environment, our results suggest that there is an increased abundance of nutrients within the host. This is supported by the shift of gene expression towards biosynthesis and protein assembly rather than amino acid degradation and nutrient scavenging within the host. In fact, the upregulation of *phaC*, suggests the availability of carbon sources in the light organ is such that excess carbon may be stored for later use within the symbiont’s cells (57). Scavenging genes, such as *volA* and *fadD*, which work in tandem to allow access to environmental fatty acids (63, 64), and *ptrA* and *tldD*, used to degrade high-molecular weight proteins making the resulting peptides available for other metabolic processes (61, 62), were downregulated in the LO samples and upregulated in the SW samples. Upregulation of genes related to serine transport (*sdaC*), synthesis of glutamate from glutamine (*gltB*), and synthesis of proline (*proA*) all suggest the increased availability of amino acids in the light organ environment compared to the seawater (58–60). This was supported by the metabolic model predictions of increased uptake of glutamate, glutamine, and valine in the LO samples. Additionally, metabolic pathways involving the degradation of branched-chain and aromatic amino acids pathways were downregulated in the LO and LSW samples compared to the SW samples. Genes involved in tryptophan biosynthesis were upregulated in the LO samples while genes encoding biotin biosynthesis, a vitamin essential to animal health, were upregulated in the LSW samples compared to the LO and SW samples. These findings support the contrasting strategies in nutrient-rich versus nutrient-poor and host versus planktonic environments when it comes to acquiring the nutrition required for growth.

The expression of the recently identified analog to the *V. fischeri syp* locus along with four other loci and several Type II secretion genes divergent in *P. mandapamensis* compared to its sister subspecies, *P. leiognathi*, were also investigated in this study (71, 72). In *V. fischeri*, the *syp,* or symbiotic polysaccharide, locus is vital to robust biofilm production and colonization of the bobtail squid light organ (105, 106). The four other loci, encoding a putative iron acquisition system, involved in copper homeostasis and sequestration, cell surface recognition and polysaccharide biosynthesis, and nitrogen scavenging and reduction of nitrite to ammonium, along with the *syp* locus were all downregulated in the LO and LSW samples compared to the SW samples. Whether this is a function of the lower nutrient availability in the SW samples or something related to the stage at which we collected the symbiotic *P. mandapamensis* samples (in established adult light organs) cannot be determined. It is worth noting that the LO samples had lower expression of these loci than the LSW samples, so it may be that these genes play a role in the initiation of symbiosis rather than its long-term maintenance. Concordantly, the Type II secretion genes *gspD, gspK,* and *gspM* were downregulated in the LO samples. These genes are involved in the general secretory pathway and are ubiquitous among gram-negative bacteria (107), but why this group of *gsp* genes are divergent in *P. mandapamensis* remains an outstanding question. We speculate that these genes may be more highly expressed in the SW samples indicating that the cells are ready to initialize the symbiosis as soon as they encounter a host. Future work investigating the functions of each of these genes will increase our knowledge of their role in the establishment of this binary symbiosis.

Although the light organ and seawater environments represent the most natural environments for this facultative symbiont, we included the LSW media as a nutrient rich non-host environment and is most often the conditions in which *P. mandapamensis* cultures are propagated in laboratory settings. We found that the gene expression profiles of the LSW samples were very similar to each other and distinct from the expression profiles of both the LO and SW samples. For example, the biotin biosynthesis operon, an essential vitamin to animal health, was upregulated in the LSW samples even though the cells were grown outside of a host. A MoxR family protein, *ravA*, along with adjacent DUF58, VWA, and *bat* genes were upregulated in the LSW samples. In *Bacteroides fragilis*, this group of genes allows the cells to survive the oxygen rich environment of the host during the infection stage, and a *Riemerella anatipestifer* MoxR knockout showed reduced pathogenicity specifically linked to a decrease in stress resistance and proliferation (80, 108). It is likely that a combination of the strategies necessary for survival in the light organ and seawater are required for growth in the LSW media. For example, in the LSW media the symbiont requires the ability to move around in its environment and does not deal with the host’s immune system responses. Therefore, it is logical that there is an increased expression of motility genes in the LSW samples relative to the LO samples. The predicted increased uptake of stearic acid, which can be broken down into acetyl-CoA to produce ATP (109), and lower secretion of carbon dioxide in the LO samples compared to the LSW samples suggest that the LSW media may be missing some metabolites provided by the host or may present chemical gradients absent in the light organ. Consequently, several chemotaxis genes are upregulated in the LSW samples compared to the LO samples.

Our results only begin to shed light on the metabolic flexibility required for *P. mandapamensis* to shift from the seawater to the host light organ environment. Validation of differentially expressed genes via RT-qPCR along with analysis of the transcriptional responses of the host would continue to clarify the cross-talk required to establish and maintain this symbiosis. Although there is much left to investigate, the genes differentially expressed in the light organ from this study set a targeted direction for empirically testing their function in the symbiosis. With these results we may better understand how facultative symbionts persist as free-living and host-associated entities and what the benefits and costs are to the microbial partners in these symbioses. This study expands our understanding of the flexibility of facultative symbiotic bacteria required for their survival in both highly variable external environments and more stable yet stressful host environments.

## Acknowledgements

We thank Dr. Athena W. Lam, James B. Henderson, and Tad Fukami for their guidance, support, and input in this project, along with the Center of Comparative Genomics at the California Academy of Sciences for their support. We also thank Emma Romàn, Hanna Osland, and Madison Dautle for comments on early versions of this manuscript. This work was funded by the National Institutes of Health (DP5-OD026405).

