## Supplemental Figure 1 for "Transcriptomic Shifts in *Photobacterium mandapamensis* during symbiosis with a *Siphamia* host"

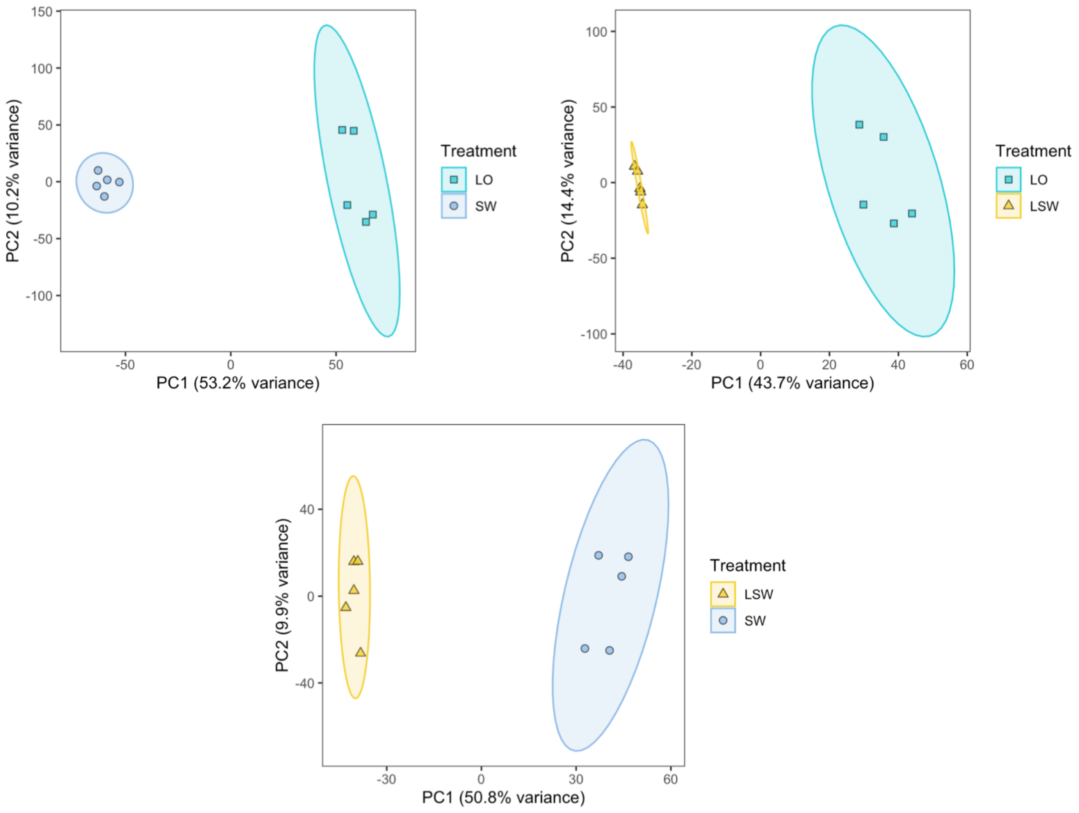


**Figure S1.** Pairwise PCA plots of the three treatments conditions (LO, LSW, and SW). Points and ellipses are colored by treatment with each point indicating a single replicate sample within the treatment. Ellipses represent the 95% confidence interval.
