## Supplemental Figure 3 for "Transcriptomic Shifts in *Photobacterium mandapamensis* during symbiosis with a *Siphamia* host"

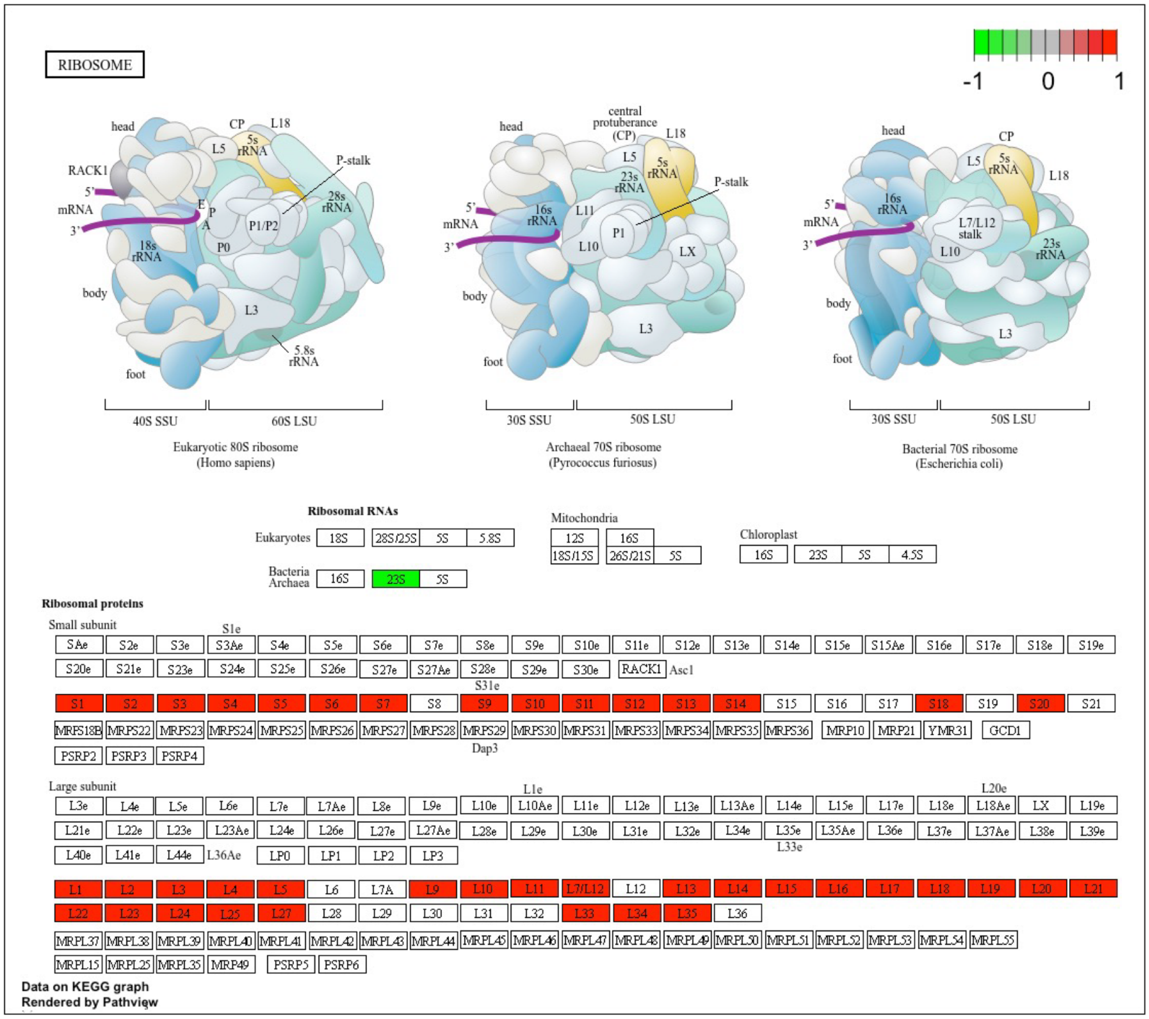


**Figure S3.** Kegg orthologs corresponding to differentially abundant genes in the ribosome pathway (map03010) were colored according to their $\log_2$ fold change value when LO samples were compared to SW samples. Positive values indicate upregulation in the LO samples and negative values indicate upregulation in the SW samples. Only DEGs with an adjusted p-value $< 0.05$ were depicted in the pathway.
